# Quantitative Chemical Probing Links Antisense Oligonucleotide Occupancy to RNA Structural Remodeling

**DOI:** 10.64898/2026.12.14.774040

**Authors:** Christopher R. Williams, Townsend M. Wheeler, Lauren D. Hagler

## Abstract

Antisense oligonucleotides (ASOs) offer a means of manipulating RNA function, yet the structural consequences of their hybridization remain difficult to predict. Here, we use concentration-dependent dimethyl sulfate mutational profiling (DMS-MaPseq) to simultaneously quantify ASO occupancy and accompanying changes in RNA accessibility within a model mRNA. We find that local and distal changes in nucleotide accessibility track with ASO occupancy, with ensemble deconvolution and single-molecule mutation correlations supporting redistribution of RNA conformational populations. Occupation of neighboring sequences produces distinct structural rearrangements, revealing structural coupling between sequences not predicted to participate in direct base-pairing interactions. Furthermore, cell-free translation measurements demonstrate that efficient target engagement under probing conditions does not necessarily translate into substantial functional inhibition. Together, these findings establish a quantitative framework for distinguishing the extent of ASO hybridization from its structural and functional consequences and highlight the utility of ASOs as molecular perturbations for investigating the network of intramolecular interactions that govern RNA accessibility.

## INTRODUCTION

Antisense oligonucleotides (ASOs) exploit the molecular recognition properties of nucleic acids to modulate RNA function.^1–4^ Whereas many ASOs reduce gene expression by recruiting RNase H, steric-blocking ASOs modulate processes such as translation and splicing by interfering with molecular interactions involving their complementary sequences.^5–7^ The selection of these sequences is often guided by their biological function. For example, ASOs targeting bacterial translation-initiation elements, including the Shine-Dalgarno (SD) sequence and start codon, were found to inhibit protein production,^8–11^ whereas those targeting inhibitory elements within eukaryotic mRNA could enhance translation.^12,13^ However, occupation of a functionally important sequence requires competition with intramolecular interactions within the target RNA.^14–16^ The influence of RNA structure on ASO hybridization and activity^17^ has motivated the development of computational approaches that account for the energetic cost of disrupting these interactions^18–21^. Less readily predicted, however, are the structural consequences of forming the intermolecular duplex, which can extend well beyond the sequence occupied by the ASO.

Sequence-specific hybridization of ASOs has long been exploited to investigate RNA folding and the functional roles of alternative RNA conformations. Early studies of the HIV-1 genomic leader demonstrated that ASOs could distinguish alternative conformations and redistribute their populations, thereby influencing RNA dimerization.^22–24^ More recently, ASOs have been used to interrogate structural ensembles of the 7SK small nuclear RNA^25^ and RORC mRNA,^26^ establishing relationships between RNA conformational populations and gene regulation. Advances in RNA chemical probing coupled within mutational profiling have facilitated such investigations by enabling nucleotide-resolution measurements of RNA accessibility and characterization of alternatives structures.^27–33^ Romero Agosto and colleagues used DMS-MaPseq to detect ASO binding to the long noncoding RNA PANDA through protection of nucleotides within the complementary sequence,^34^ whereas Allan and coworkers used ASO-induced structural perturbations to identify long-range base-pairing interactions with a functionally important pseudoknot in coronavirus genomes (SEARCH-MaP).^35^ These studies collectively establish ASOs as versatile tools for probing alternative RNA conformations and illustrate the utility of chemical probing for characterizing both inter- and intramolecular interactions.^36^ However, differences in the magnitude of ASO-induced structural rearrangements may reflect differences in the extent of hybridization or differences in the structural consequences of occupying particular sequences. Simultaneously quantifying ASO occupancy and changes in nucleotide accessibility would provide a means of distinguishing these contributions.

Here, we use concentration-dependent DMS-MaPseq to simultaneously quantify ASO occupancy and accompanying changes in nucleotide accessibility within a green fluorescent protein (GFP) mRNA containing bacterial translation-initiation elements. We examine the structural consequences of targeting the SD sequence and start codon and compare these responses with those accompanying hybridization elsewhere in the RNA. We find that changes in nucleotide accessibility both proximal and distal to the complementary sequence track with ASO occupancy. Ensemble deconvolution and correlations between chemical modifications within individual RNA molecules reveal that hybridization redistributes RNA conformational populations characterized by coordinated differences in nucleotide accessibility. Occupation of neighboring and overlapping sequences produces distinct structural responses, including changes in the accessibility of sequences not predicted to participate in direct base-pairing interactions. Coupling these measurements with cell-free translation experiments illustrates the distinction between the extent of hybridization and the functional consequences of targeting distinct RNA sequences. Together, these measurements establish a quantitative framework for characterizing the structural consequences of ASO hybridization and exploiting ASOs as modulators of RNA conformational ensembles.

## RESULTS

### Quantitative Chemical Probing Reveals ASO Binding and Accompanying Changes in RNA Accessibility

To examine the structural consequences of ASO hybridization, we designed seven 18-nucleotide (nt) ASOs complementary to distinct regions of an 825-nt GFP mRNA. Three ASOs were selected on the basis of functional relevance, targeting the SD sequence (pSD, nts 43–60), start codon (pAUG, nts 61–78), or both translation-initiation elements (pSDAUG, nts 48–65). The remaining four ASOs were selected on the basis of predicted RNA accessibility using OligoWalk^37^ and Sfold^20^ (Table S1; Figure S1). This panel enabled us to examine the structural consequences of occupying functionally important sequences and to determine whether analogous structural responses accompany hybridization elsewhere in the RNA.

We probed the RNA by DMS-MaPseq, which reports on the accessibility of the Watson-Crick-Franklin base-pairing faces of adenine and cytosine.^36,38^ Formation of an ASO–RNA duplex is expected to protect nucleotides within the complementary sequence (Figure 1A), whereas displacement of competing intramolecular interactions can increase reactivity elsewhere in the RNA.^39^ Redistribution of these interactions may also increase or decrease accessibility of nucleotides outside the ASO-binding site, reflecting structural consequences beyond the formation of the intermolecular duplex.^35^ To distinguish these changes from experimental variability, we compared DMS reactivity profiles obtained from independently prepared samples of the unbound GFP mRNA (Figure 1B). Mutation fractions were highly reproducible (representative R^2^ = 0.97; Figure 1C), enabling us to establish empirical thresholds for detecting changes in reactivity using normalized differences (ND; Figure 1D; Methods).^40^ Addition of pAUG (195 nM) resulted in pronounced protection of nucleotides within its complementary sequence (Figure 1E,F). Across the transcript, 9% and 8% of evaluated nucleotides exhibited normalized differences below and above the empirical thresholds, respectively (Figure 1G). Protection within the complementary sequence was observed for all seven ASOs examined, including those targeting sequences disfavored by accessibility-based predictions (Figure S2). Thus, functionally important sequences within the GFP mRNA could be occupied by complementary ASOs despite differences in their predicted accessibility. Furthermore, the accompanying increases and decreases in nucleotide reactivity outside the complementary sequences demonstrate that chemical probing can simultaneously detect ASO hybridization and its effects on nucleotide accessibility elsewhere in the RNA.

**Figure 1.**
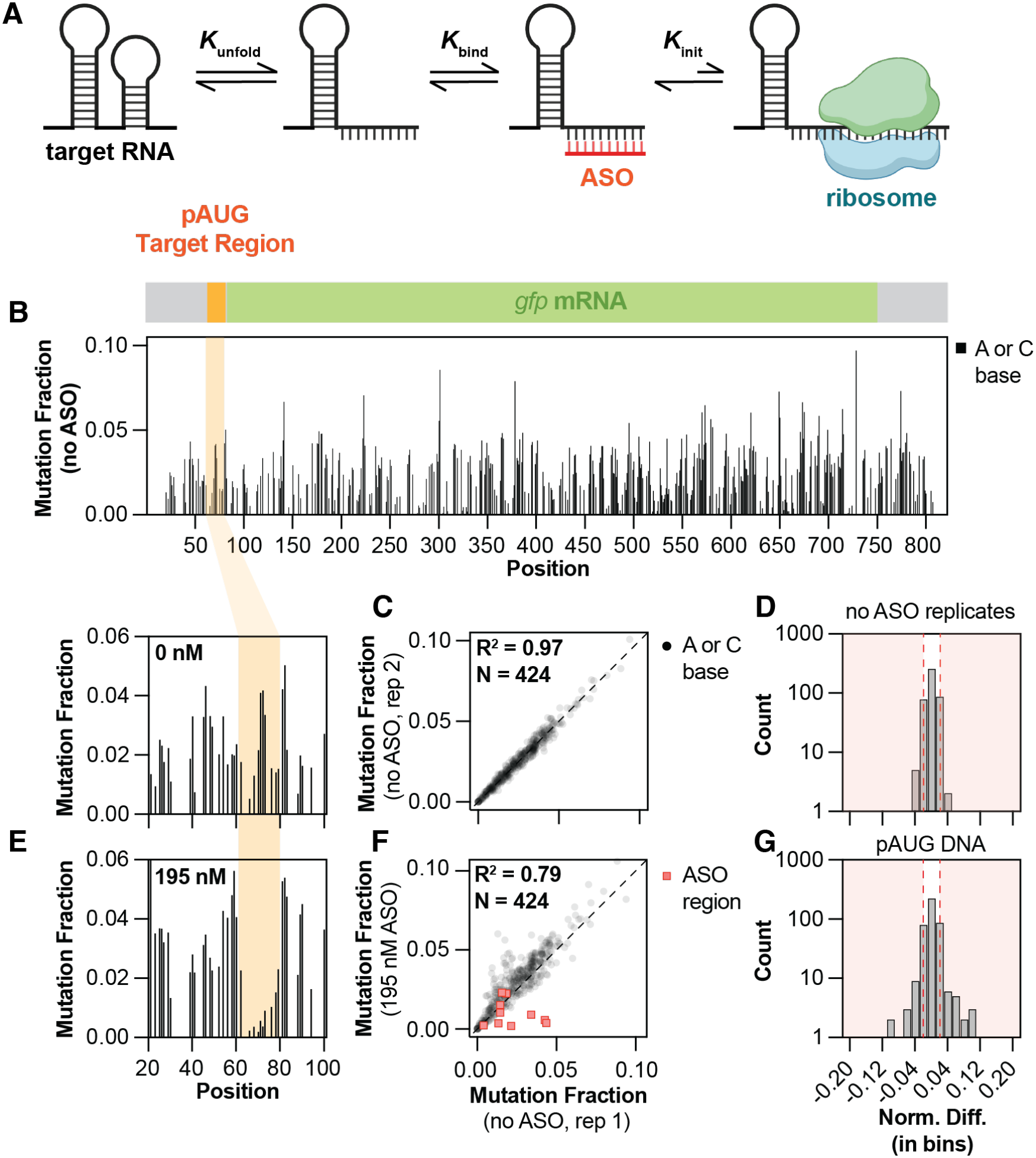
Quantitative chemical probing of ASO-induced changes in RNA accessibility. (A) Model illustrating the competition between intramolecular base-pairing interactions within an RNA and intermolecular base-pairing interactions between the RNA and ASO. The observed DMS reactivity of an individual nucleotide reflects its reactivity in the ASO-bound and unbound RNA weighted by the relative populations of these states. (B) DMS mutation fractions across the GFP mRNA in the absence of ASO and expanded view of the region surrounding the sequence complementary to pAUG. (C) Comparison of mutation fractions obtained from independent measurements of the GFP mRNA in the absence of ASO. (D) Distribution of normalized differences in mutation fractions between independent no-ASO measurements. Dashed lines indicate empirical thresholds used to identify changes exceeding experimental variability. (E) DMS mutation fractions in the region surrounding the pAUG complementary sequence in the presence of 195 nM pAUG DNA. (F) Comparison of mutation fractions obtained in the presence and absence of pAUG, with nucleotides within the complementary sequence indicated in red. (G) Distribution of normalized differences in mutation fractions obtained in the presence and absence of pAUG.

### Quantifying the Relationship between ASO Occupancy and RNA Structural Rearrangements

To simultaneously quantify ASO hybridization and accompanying structural rearrangements, we probed the GFP mRNA (27.9 nM) in the presence of increasing concentrations of pAUG (8.7–420 nM). If the observed mutation fraction reflects a population-weighted average of the reactivities of ASO-bound and unbound RNA, the mutation fraction at nucleotide *i* is related to fractional ASO occupancy by

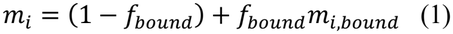

Thus, the magnitude of the change in DMS reactivity relative to that observed at saturating ASO concentrations reports on the fraction of RNA bound by the ASO, assuming fixed endpoint reactivities and near-complete occupancy at saturation.^41^ Nucleotides within the pAUG complementary sequence exhibited progressive decreases in reactivity, from which we determined fractional occupancy (Figure 2A,B). Analysis using the Morrison tight-binding equation^42^ gave a dissociation constant of 9.5 nM (one-sided 95% confidence). Because this is well below the RNA concentration, binding is effectively stoichiometric over the titration, and the data do not constrain *K*_d_ further; we therefore use fractional occupancy rather than dissociation constants to characterize target engagement.

**Figure 2.**
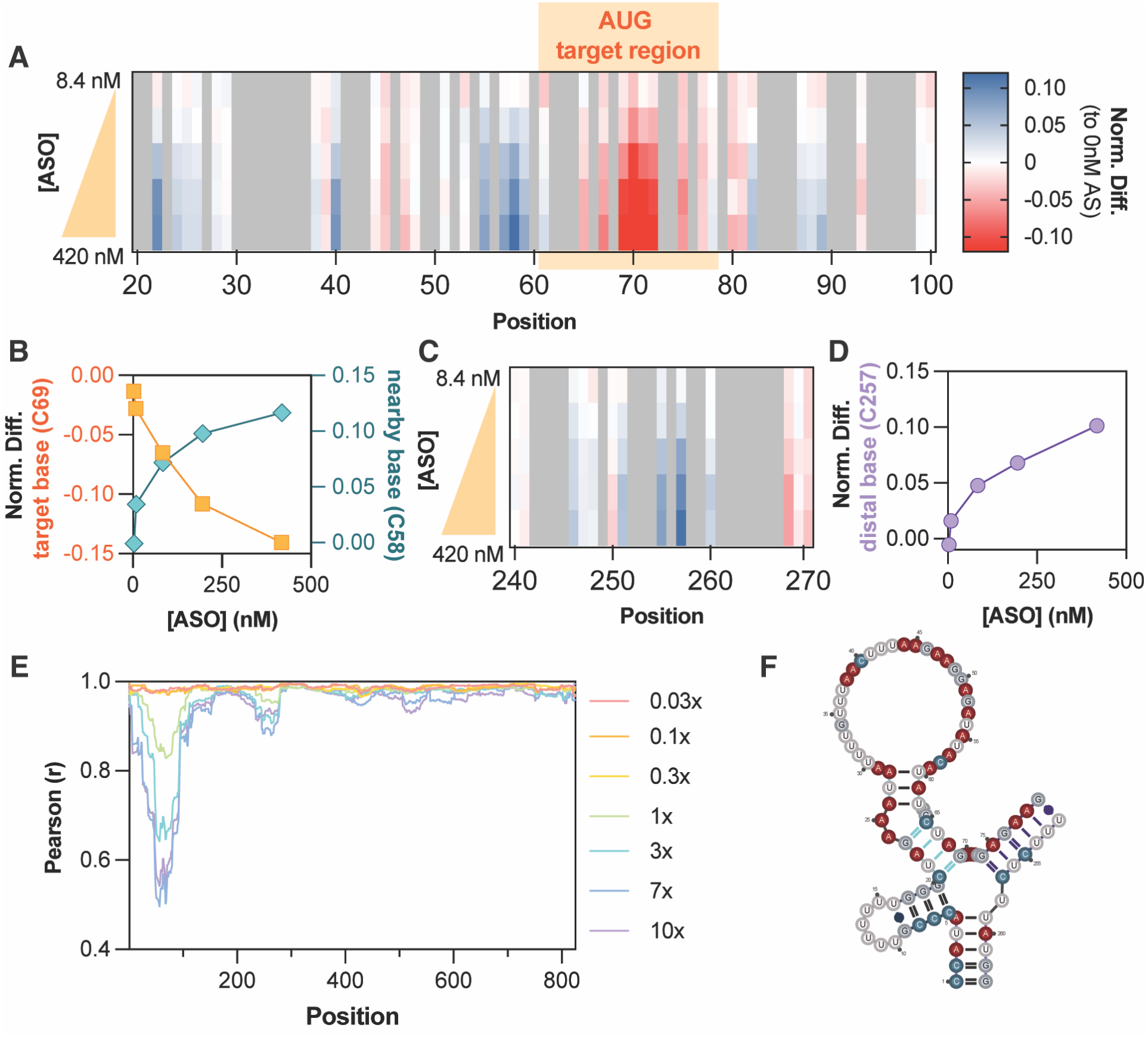
Local and distal changes in RNA accessibility are coupled to ASO occupancy. (A) Normalized differences in DMS mutation fractions for nucleotides 20–100 as a function of pAUG concentration. (B) Fractional ASO occupancy determined from protection of nucleotides within the complementary sequence and concentration-dependent structural response at C58. (C) Normalized differences in mutation fractions for nucleotides 240–270 as a function of pAUG concentration. (D) Fractional structural response at C257 as a function of pAUG concentration or occupancy. (E) Local Pearson correlation between DMS reactivity profiles obtained in the presence and absence of pAUG, calculated over a rolling 10-nt window. (F) Predicted intramolecular base-pairing interactions involving the pAUG complementary sequence and distal regions of the RNA.

An advantage of quantifying occupancy using chemical probing is that the structural response to hybridization can be measured in the same experiment. Whereas C69 exhibited decreased reactivity upon pAUG hybridization, C58, located immediately upstream of the complementary sequence, exhibited a concentration-dependent increase in reactivity (Figure 2B). A similar increase was observed at C257, nearly 180 nt downstream of the binding site (Figure 2C,D). Comparison of fractional reactivity changes at C58 and C257 with fractional occupancy determined from target-site protection revealed a near-linear relationship at both positions (Figure S3A). Thus, the magnitude of the structural response at both proximal and distal nucleotides could be related directly to the extent of ASO hybridization.

To examine the structural basis for these responses, we compared reactivity profiles across the transcript using a rolling 10-nt correlation analysis (Figure 2E). Regions exhibiting concentration-dependent changes in reactivity included nts 255–260, which are predicted to participate in intramolecular base-pairing interactions with the sequence complementary to pAUG (Figure 2F). Displacement of these interactions upon formation of the intermolecular duplex provides a potential explanation for the increased accessibility of C257.

This agreement between the fractional ASO occupancy and fraction structural responses raises the question of whether the progressive changes in population-averaged reactivity reflect redistribution between discrete conformational populations or progressive changes in the structures of these populations. To distinguish between these possibilities, we deconvolved DMS-MaPseq reads spanning nts 1–150 across two independent pAUG titrations using SEISMIC-RNA.^35^ We resolved two distinct conformational populations in the absence of ASO (states A and B) and a third population (state C) characterized by protection within the complementary sequence and a distinct reactivity profile outside this sequence (Figure S3B). Notably, the reactivity profile of state C differed from those of both unbound populations even when nucleotides within the complementary sequence were excluded from the comparison. Thus, the ASO-bound population was distinguishable from the unbound populations based on changes in nucleotide accessibility beyond the site of intermolecular duplex formation. With increasing ASO concentration, state C became the predominant population, with no additional conformational states resolved at intermediate ASO concentrations (Figure S3B). Where the bound population was resolved at sub-saturating ASO concentrations, its population was comparable to the bound fraction estimated from population-averaged reactivities. Thus, the progressive changes in nucleotide accessibility accompanying pAUG hybridization are consistent with redistribution between discrete conformational populations.

Although ensemble deconvolution establishes that hybridization redistributes conformational populations within the first 150 nucleotides, the changes in accessibility observed at more distal nucleotides raise the question of whether these regions undergo coordinated structural rearrangements within individual RNA molecules. To address this question, we generated sequencing libraries spanning the first 300 nucleotides of the transcript and quantified pairwise co-mutation using a Cochran–Mantel–Haenszel test^**43–45**^ stratified by the number of other mutations on each read to account for differences in overall modification levels among individual RNA molecules. At equimolar concentrations of RNA and ASO, nucleotides exhibiting increased reactivity upon pAUG hybridization were strongly positively correlated (median *z* = 9.2), including nucleotides separated by more than 200 nt in primary sequence (A20 and C257; *z* = 28.6; Figure S4). Conversely, mutations within the pAUG complementary sequence were negatively correlated with mutations at nucleotides exposed upon hybridization. Together, the agreement between local and distal fractional structural responses, ensemble deconvolution, and concentration-dependent mutation correlations supports a model in which pAUG hybridization redistributes the RNA between conformational populations characterized by coordinated differences in nucleotide accessibility spanning much of the 5′ domain.

### Occupation of Neighboring Functional Sequences Produces Distinct Structural Rearrangements

Having established that occupation of the start codon is accompanied by coordinated changes in nucleotide accessibility elsewhere in the RNA, we next asked how occupation of neighboring functional sequences influences these structural responses. In particular, we sought to determine whether targeting the SD sequence or start codon alters the accessibility of other elements involved in translation initiation. We first characterized the relative accessibility of nucleotides within the translation-initiation region of the unbound RNA. Using DMS reactivities to estimate the fraction of each nucleotide in an accessible state, we calculated apparent per-nucleotide opening free energies^14,46,47^:

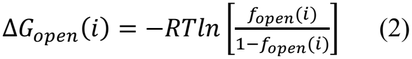

These values provide a relative energetic description of nucleotide accessibility, with more positive values corresponding to less accessible nucleotides under the assumed two-state description and normalization (Methods). Whereas nucleotides within the SD sequence exhibited a mean opening free energy of +0.17 kcal/mol, nucleotides within the intervening spacer were less accessible (+0.54 kcal/mol; Figure 3A). A61, the adenosine within the start codon, exhibited an opening free energy of +0.67 kcal/mol. DMS-directed partition function calculations^48,49^ predict that the translation-initiation region participates in long-range base-pairing interactions with downstream sequences within the GFP coding region (Figure 3B).

**Figure 3.**
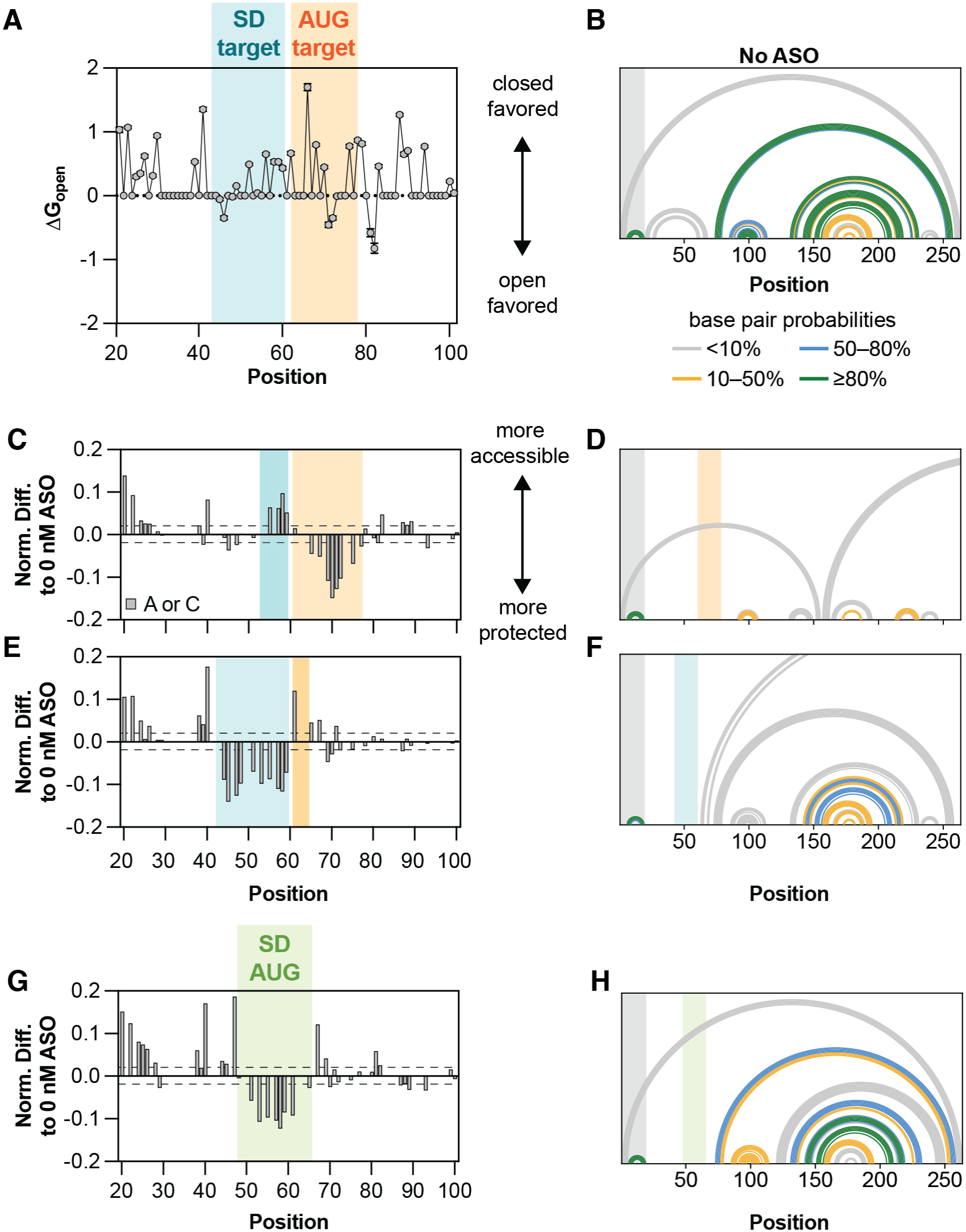
Hybridization to neighboring RNA sequences produces distinct structural rearrangements. (A) Apparent per-nucleotide opening free energies (ΔGopen) for nts 20–100 of the unbound GFP mRNA. Shaded regions indicate sequences complementary to pSD and pAUG. (B) DMS-directed base-pairing probabilities for interactions involving nts 1–263 of the unbound RNA. (C, E, G) Normalized differences in DMS reactivity upon hybridization of pAUG, pSD, and pSDAUG, respectively, at saturating ASO concentrations relative to their corresponding no-ASO controls. Dashed lines indicate empirical thresholds for significant changes in DMS reactivity. (D, F, H) DMS-directed base-pairing probabilities for the RNA in the presence of saturating concentrations of pAUG, pSD, and pSDAUG, respectively. Base-pairing probabilities were calculated for the full-length 825-nt transcript, with nucleotides complementary to each ASO constrained to be single-stranded in the corresponding ASO-bound condition. Arcs indicate base pairs with probabilities and are colored according to their probabilities.

Upon hybridization of pAUG, all four DMS-reportable nucleotides within the spacer exhibited increased reactivity, whereas three of the four reportable nucleotides within the SD sequence exhibited decreased reactivity (Figure 3C). The increased reactivity at C229, C255, and C257 is consistent with the predicted disruption of several high-probability helices within the 5′ domain (Figure 3D). Conversely, hybridization of pSD protected nucleotides within the spacer and increased the reactivity of A61 by 2.8-fold (Figure 3E). Thus, occupation of either of two neighboring sequences increased the accessibility of nucleotides within the sequence targeted by the other ASO. However, the increased reactivity at C255 and C257 observed upon pAUG hybridization was not observed upon pSD hybridization, consistent with distinct structural responses to occupation of neighboring sequences (Figure 3F). Hybridization of pSDAUG protected both translation-initiation elements (Figure 3G) and, despite overlapping the complementary sequences of both pSD and pAUG, was predicted to preserve more of the intramolecular interactions present in the unbound RNA (Figure 3H). The structural consequences of occupying these neighboring sequences therefore cannot be inferred solely from their proximity or the extent of overlap between their complementary sequences. Rather, occupation of distinct sequences within the translation-initiation region produces distinct patterns of nucleotide accessibility, including at nucleotides well outside this region.

### ASO-Induced Structural Responses Range from Local Remodeling to Indirect Structural Coupling

The extensive structural rearrangements accompanying pAUG hybridization raise the question of whether comparable rearrangements are a general consequence of ASO hybridization or depend on the sequence occupied. To examine these possibilities, we extended our analysis to ASOs targeting internal sequences within the GFP coding region. We next examined p169, which targets an internal sequence within the GFP coding region (nts 169-186). As observed for pAUG, pSD, and pSDAUG, increasing concentrations of p169 resulted in progressive decreases in reactivity within the complementary sequence, consistent with ASO hybridization. Additionally, a pronounced increase in reactivity at C187, immediately adjacent to the 3’ boundary of the ASO-binding site (Figure 4B) was also observed. The reactivity of C187 increased approximately 30-fold, with substantial increases observed even at sub-stoichiometric ASO concentrations. As observed for pAUG, ensemble deconvolution resolved a reproducible ASO-bound population whose abundance increased with ASO concentration (Figure S5A). However, in contrast to the spatially distributed structural responses of accompanying pAUG hybridization, occupancy-dependent changes in reactivity outside the p169 complementary sequence were largely restricted to neighboring nucleotides, consistent with hybridization to a more accessible region of the RNA (Figure S5B). Whereas hybridization of both ASOs was accompanied by occupancy-dependent structural responses, the spatial extent of these responses differed substantially. Efficient ASO hybridization can therefore be accompanied by pronounced local changes in nucleotide accessibility without extensive remodeling of distal regions of the RNA.

**Figure 4.**
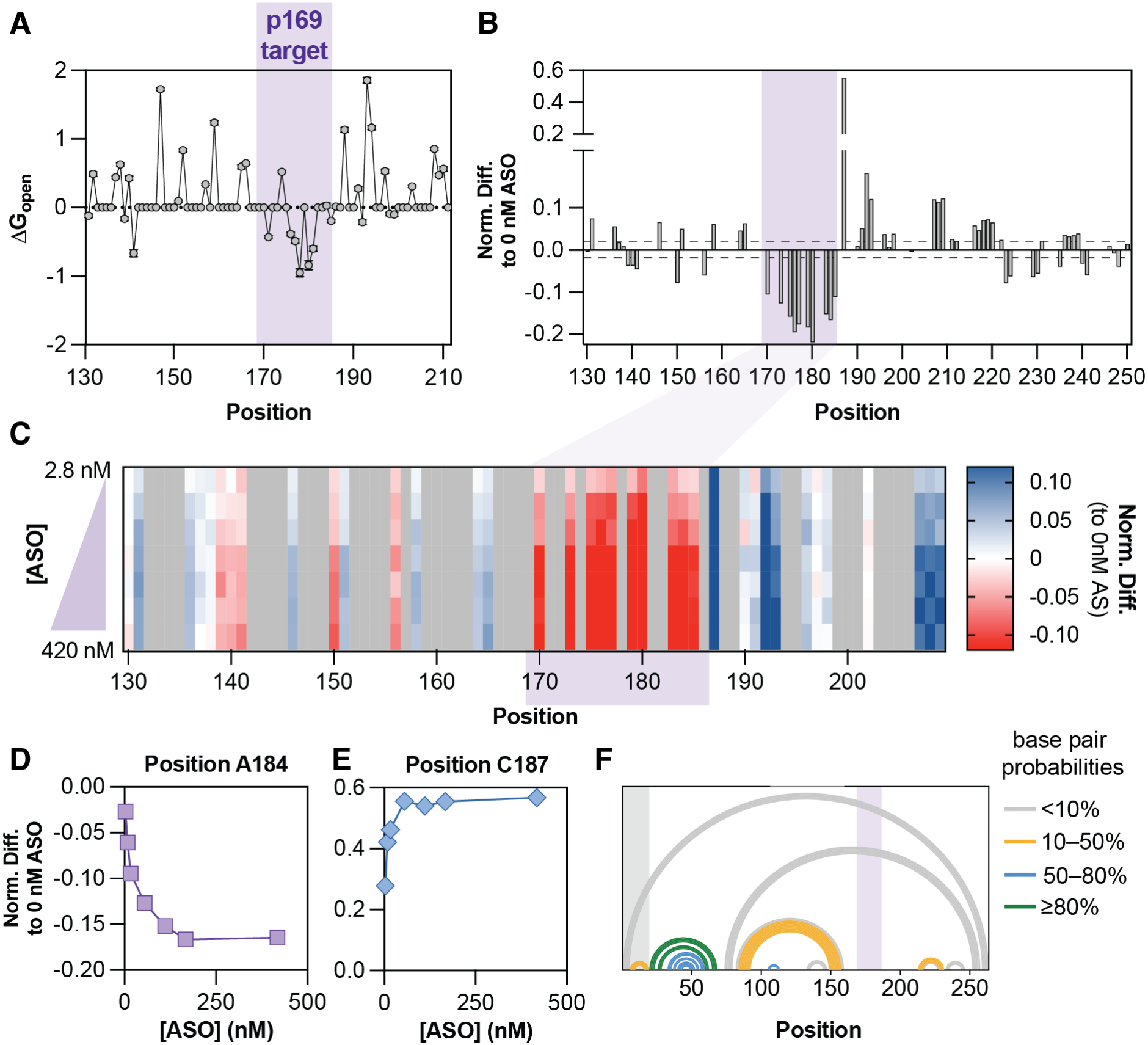
ASO hybridization reveals local and indirect structural coupling within the GFP mRNA. (A) Apparent opening free energies of nucleotides surrounding the p169 complementary sequence. (B) Normalized differences in mutation fractions upon hybridization of p169 (195 nM). (C) Normalized differences in DMS mutation fractions for nucleotides 130–208 as a function of p169 concentration. (D, E) Fractional ASO occupancy determined from protection of nucleotides within the complementary sequence (A184) and concentration-dependent structural response at C187. (F) DMS-directed base-pairing probabilities for the RNA in the presence of saturating concentrations of p169. Base-pairing probabilities were calculated for the full-length 825-nt transcript, with nucleotides complementary to the ASO constrained to be single-stranded in the corresponding ASO-bound condition. Arcs indicate base pairs with probabilities and are colored according to their probabilities.

We next asked whether occupation of one sequence could influence the accessibility of another sequence even in the absence of predicted direct base-pairing interactions between them. The sequences complementary to p636 (nts 636–653) and p665 (nts 665–682) are separated by 11 intervening nucleotides Similar to p169, hybridization of p636 resulted in a pronounced increase in reactivity at the nucleotide immediately downstream of its complementary sequence (C654). Hybridization of p636 also increased the accessibility of nucleotides within the p665 binding site, whereas hybridization of p665 reciprocally increased the accessibility of nucleotides within the p636 binding site (Figure S6). DMS-directed secondary structure models do not predict appreciable direct base pairing between these two complementary sequences, suggesting that the reciprocal changes in accessibility may arise through redistribution of intervening or other intramolecular interactions.

Despite comparable protection within their respective complementary sequences at the highest ASO concentration, p665 produced smaller changes in nucleotide reactivity outside its binding site than p636. Interestingly, DMS-directed partition function calculations predict that p636 largely preserves the intramolecular interactions present in the unbound RNA, whereas p665 produces more extensive redistribution of base-pairing interactions. This distinction illustrates that the magnitude of experimentally observed changes in nucleotide accessibility need not directly reflect the extent of redistribution of base-pairing interactions predicted by secondary structure models. More broadly, these observations suggest that the structural consequences of ASO hybridization depend on the network of intramolecular interactions involving the occupied sequence and may include changes in the accessibility of sequences not predicted to interact directly with the ASO-binding site.

### The Functional Consequences of ASO Hybridization Depend on the Targeted Sequence

Our structural measurements demonstrate that ASOs can occupy both translation-initiation elements and internal coding sequences within the GFP mRNA while producing distinct patterns of nucleotide accessibility. We next asked whether efficient hybridization to these sequences was accompanied by comparable functional inhibition. We measured GFP production in an E. coli cell-free translation system in the presence of pAUG and pSD, which target distinct translation-initiation elements, or p169, which targets an internal coding sequence selected on the basis of predicted accessibility. To examine whether functional inhibition depends on the opportunity for ASO hybridization during RNA folding, we compared conditions in which the ASO was present during RNA folding with those in which the ASO was introduced following a 30-min RNA folding period.

At a 10-fold molar excess of ASO (4528 nM ASO, 452.8 nM RNA), pAUG and pSD inhibited GFP production by 91.8 ± 1.9% and 89.4 ± 0.6%, respectively, when present during RNA folding (Figure 5A; mean ± SD, n = 2). Both ASOs retained substantial inhibitory activity when added to prefolded RNA, inhibiting GFP production by 88.2 ± 0.1% and 88.5 ± 1.0%, respectively. In contrast, an ASO complementary to an unrelated RNA sequence (ftsI) did not inhibit GFP production, supporting the sequence dependence of the observed inhibition. Preliminary measurements with p169 yielded substantially less inhibition under both cofolding (47.1%) and prefolding (25.2%) conditions. Thus, despite efficient target engagement under the chemical probing conditions, occupation of distinct sequences was not accompanied by comparable functional inhibition.

**Figure 5.**
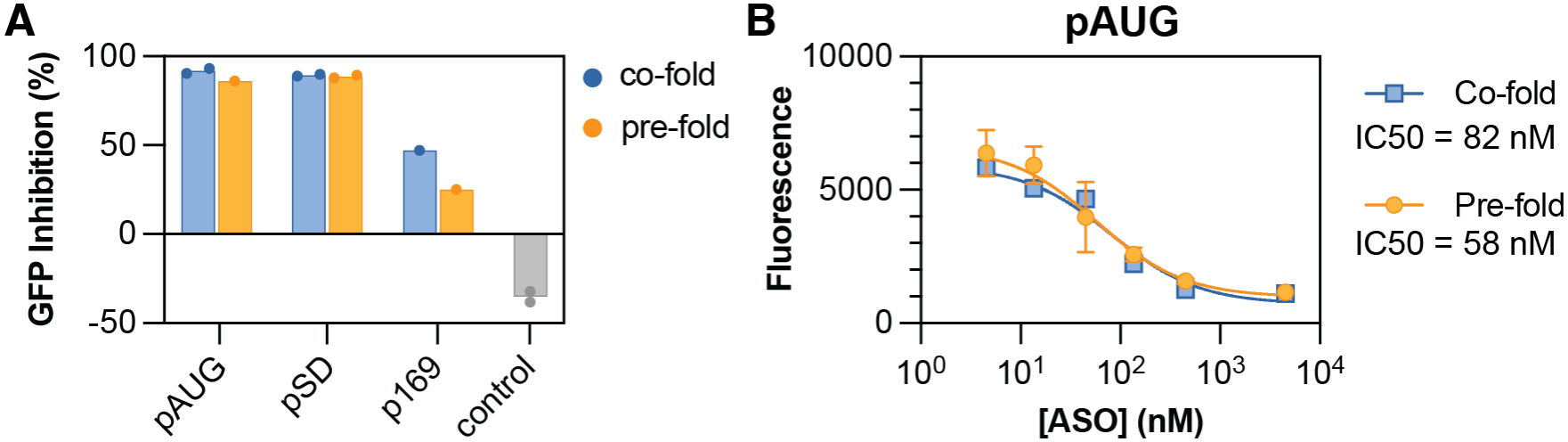
Functional consequences of ASO hybridization to distinct sequences within the GFP mRNA. (A) Inhibition of GFP production in an E. coli cell-free translation system at a 10-fold molar excess of ASO under conditions in which the ASO was present during RNA folding (cofolded) or introduced following a 30-min RNA folding period (prefolded). Data are reported as mean ± SD for pAUG and pSD (n = 2) and ftsI (n = 3); measurements for p109 represent individual reactions. (B) Concentration-dependent inhibition of GFP production by pAUG under cofolding and prefolding conditions. Solid lines represent fits to a Hill equation.

To further examine the influence of RNA folding on functional inhibition, we measured GFP production across a range of pAUG concentrations (4.52–4538 nM) under both cofolding and prefolding conditions (Figure 5B). Fits to a Hill equation yielded apparent half-maximal inhibitory concentrations of 62 nM (95% CI: 38–102 nM) and 81 nM (95% CI: 64–102 nM) for prefolded and cofolded RNA, respectively, with comparable fitted maximal inhibition (84% and 82%, respectively). Thus, neither the concentration dependence nor the magnitude of inhibition was detectably altered by the order of ASO addition. These observations are consistent with our chemical probing measurements demonstrating efficient hybridization of ASOs to prefolded RNA and indicate that the presence of the ASO during RNA folding is not required for substantial translational inhibition.

Together, these results illustrate the distinction between identifying sequences favorable for ASO hybridization and identifying sequences whose occupation elicits a desired functional response. Whereas accessibility-based predictions provide information about the energetic favorability of intermolecular duplex formation, concentration-dependent chemical probing provides a means of experimentally evaluating target engagement and the accompanying structural consequences of occupying functionally important sequences.

## DISCUSSION

Although ASOs recognize RNA through sequence-specific intermolecular base-pairing interactions, the structural consequences of hybridization need not be restricted to the complementary sequence. Previous applications of chemical probing have demonstrated the utility of ASOs for identifying intramolecular base-pairing interactions and perturbing RNA conformational populations. Here, we extend these approaches to simultaneously quantify ASO occupancy and the magnitude of the accompanying changes in RNA accessibility. The ability to measure both properties within a single experiment provides an opportunity to distinguish structural responses arising from differences in the extent of hybridization from those arising from occupation of distinct RNA sequences. By applying this approach to ASOs targeting different regions of a GFP mRNA and coupling these measurements with a functional readout, we gain three insights into the relationship between ASO hybridization, RNA structural rearrangements, and function.

First, we find that changes in nucleotide accessibility both proximal and distal to the complementary sequence track with ASO occupancy. The concentration-dependent increases in reactivity at C58 and C257 accompanying pAUG hybridization illustrate how formation of an intermolecular duplex at a defined sequence can influence structural properties elsewhere in the RNA. The agreement between fractional structural responses at these nucleotides and fractional ASO occupancy is consistent with redistribution between conformational populations characterized by distinct reactivities at both proximal and distal positions. Ensemble deconvolution provides further support for this interpretation. Whereas the unbound RNA populates two distinguishable conformations within the first 150 nucleotides, hybridization of pAUG favors a single resolved population with a reactivity profile distinct from either unbound state, even when nucleotides within the complementary sequence are excluded from the comparison. Furthermore, the positive associations between mutations at nucleotides exposed upon hybridization and their negative associations with mutations within the complementary sequence indicate that these differences in accessibility are coordinated within individual RNA molecules. The concentration dependence of these associations is consistent with their arising from redistribution between ASO-bound and unbound populations. Together, these observations provide a molecular basis for the progressive changes in population-averaged reactivity observed with increasing ASO concentration.

Second, the structural consequences of ASO hybridization depend on the identity of the occupied sequence and the intramolecular interactions in which it participates. Within the translation-initiation region, hybridization of pAUG increases the accessibility of the spacer, whereas hybridization of pSD increases the accessibility of the start codon. Despite targeting neighboring sequences, these ASOs also produce distinct changes in accessibility within distal regions of the RNA. Conversely, hybridization of p169 produces pronounced changes in nucleotide accessibility that are largely restricted to regions immediately surrounding its complementary sequence. Thus, efficient hybridization need not be accompanied by extensive structural remodeling, and relatively small differences in the position of ASO hybridization can produce distinct structural responses.

The reciprocal changes in accessibility observed upon hybridization of p636 and p665 further suggest that structural responses to ASO hybridization need not arise solely from displacement of intramolecular interactions directly involving the complementary sequence. Rather, occupation of one sequence may redistribute a network of competing intramolecular interactions, thereby influencing the accessibility of sequences to which it does not directly base pair. Such indirect structural coupling has implications for the use of ASOs both as probes of RNA structure and as modulators of RNA function. In the former case, changes in nucleotide accessibility upon ASO hybridization may identify structurally coupled sequences without necessarily identifying direct base-pairing partners. In the latter case, this coupling raises the possibility of modulating the accessibility of regulatory elements without directly occupying them.

Third, efficient target engagement does not necessarily result in substantial functional inhibition. Although hybridization of pAUG and pSD produced distinct structural responses within the translation-initiation region, targeting either regulatory element resulted in substantial inhibition of GFP production. In contrast, p169 exhibited efficient target engagement under the chemical probing conditions but comparatively little functional inhibition, despite targeting a sequence favored by accessibility-based predictions. For steric-blocking ASOs, these observations motivate an approach in which sequences are selected on the basis of their biological function and subsequently evaluated experimentally for the extent and structural consequences of hybridization. Whereas accessibility-based predictions provide valuable information for anticipating favorable sites of intermolecular duplex formation, concentration-dependent chemical probing provides a means of determining whether functionally important sequences can be occupied and identifying structural responses that may influence the functional consequences of their occupation. Importantly, these measurements can help distinguish limitations in molecular recognition from limitations in the functional consequences of targeting a particular sequence when occupancy is determined under functionally relevant conditions.

Several limitations of the present study warrant consideration. Our experiments focus on a single mRNA, and the extent to which comparable structural responses occur in other RNAs remains to be determined. Additionally, sequencing read lengths limit our ability to resolve conformational populations spanning the entire transcript. Although correlations between chemical modifications support coordinated changes in nucleotide accessibility across the first 260 nucleotides of the GFP mRNA, whether structural responses in more distal regions occur within these same conformational populations remains unresolved. Furthermore, although DMS-directed secondary structure models provide potential molecular explanations for the observed changes in accessibility, these measurements do not uniquely establish the identities of the intramolecular base pairs redistributed upon ASO hybridization. Measurements of conformational populations do not distinguish whether ASO hybridization proceeds through preferential recognition of preexisting conformations or structural rearrangement following initial binding. Finally, the translation experiments do not distinguish the contributions of direct steric obstruction and accompanying structural rearrangements to functional inhibition. Further, differences between chemical probing and translation conditions may influence the extent of target engagement. Measuring occupancy and structural responses under conditions matched to functional measurements will be important for quantitatively distinguishing these contributions.

Although the present work was motivated by the development of antisense antibiotics, the capacity of ASOs to redistribute intramolecular interactions has broader implications for the modulation of RNA function. Eukaryotic mRNAs contain numerous regulatory elements whose accessibility influences translation, splicing, and recognition by RNA-binding proteins. The ability to selectively expose or occlude these elements through hybridization to structurally coupled sequences could expand the repertoire of RNA sequences that can be targeted to achieve a desired functional response. Beyond their use as modulators of RNA function, ASOs provide a means of systematically perturbing RNA conformational populations without altering the underlying RNA sequence. By varying ASO concentration and simultaneously measuring the extent of hybridization and accompanying structural responses, it becomes possible to relate the accessibility of individual nucleotides to the populations of distinct RNA conformational states. Coupling these measurements with functional readouts provides an opportunity to establish quantitative relationships between RNA conformational populations and biological activity. Ultimately, such relationships could inform the design of ASOs that modulate RNA function not simply through occupation of a complementary sequence but through controlled redistribution of RNA conformational ensembles.

## DATA AVAILABILITY

Sequencing data, processed mutation fraction profiles, ensemble deconvolution outputs, and analysis scripts will be deposited in NCBI GEO. Additional numerical results and oligonucleotide sequences are provided in the Supporting Information.

## Notes

### Competing Interest Statement

The authors have declared no competing interest.

### Funding

- Howard Hughes Medical Institute: Hanna H. Gray Fellowship

